# GDF15 mediates behavioral fatigue induced in mice by mitochondrial dysfunction and endoplasmic reticulum stress, but not by systemic inflammation

**DOI:** 10.64898/2026.12.18.774980

**Authors:** Brandon Chelette, Chinenye Chidomere, Lisa Abe, Robert Dantzer

## Abstract

Inflammation, mitochondrial dysfunction, and endoplasmic reticulum stress share the ability to induce the integrated stress response. This conserved response to cellular stressors leads to the production and release of soluble mediators, such as Growth Differentiation Factor 15 (GDF15). In addition to its local activity, GDF15 has been proposed to transmit somatic distress to the brain by activating its specific brain receptor, GDNF Family Receptor Alpha-Like (GFRAL). We have previously reported that activation of GDF15 signaling in response to cisplatin-induced mitochondrial dysfunction mediates the behavioral fatigue that develops in mice treated with this chemotherapeutic agent. The present study aims to achieve two goals: first, to evaluate whether the fatigue-inducing effects of GDF15 extend beyond the initial mitochondrial dysfunction that triggered it; second, to determine whether GDF15 also mediates fatigue caused by other types of cellular stress, such as endoplasmic reticulum stress and inflammation. In all experiments, behavioral fatigue was measured by decreased voluntary wheel running in mice of both sexes. We first confirmed that administration of the GFRAL-neutralizing antibody alleviated behavioral fatigue induced by cisplatin injected daily over two 5-day cycles separated by a 5-day rest. E then demonstrated that the protective effect of the GFRAL-neutralizing antibody was the same whether it was administered preventively, before and during chemotherapy, or curatively, after completion of chemotherapy. To test the generality of the role of endogenous GDF15 in the behavioral effects of other forms of cellular stress, we induced systemic inflammation with an infraseptic dose of lipopolysaccharide injected intraperitoneally, and compared its effects to those of the activation of endoplasmic reticulum stress by the intraperitoneal administration of tunicamycin. Both treatments substantially increased plasma GDF15 levels. Administration of a GFRAL-neutralizing antibody alleviated only behavioral fatigue induced by tunicamycin but not by lipopolysaccharide. Because GFRAL immunoneutralization blocks circulating GDF15 from acting in the brain, the dissociation between the positive effects of this intervention on behavioral fatigue induced by mitochondrial dysfunction and endoplasmic reticulum stress and the lack of effect of the same intervention on the behavioral fatigue induced by inflammation indicates that GDF15 does not mediate all behavioral consequences of cellular stress.

**Highlights:**

- Cisplatin, tunicamycin, and lipopolysaccharide increase circulating GDF15 in mice
- Immunoneutralization of GFRAL prevents the development of cisplatin-induced behavioral fatigue and facilitates its recovery
- Immunoneutralization of GFRAL prevents tunicamycin- but not lipopolysaccharide-induced behavioral fatigue

## 1. INTRODUCTION

Fatigue is often defined as “an overwhelming, debilitating, and sustained sense of exhaustion that decreases one’s ability to carry out daily activities, including the ability to work effectively and to function at one’s usual level in family or social roles” (1). In this definition, “exhaustion” encompasses not only the inability to sustain physical and sometimes mental activity but also the lack of energy to do so. Despite its high prevalence in physically ill patients, the exact nature and pathophysiology of fatigue have remained largely elusive. Studies on the relationship between the immune system and the central nervous system have provided a new perspective on the mechanisms of fatigue by showing that inflammation does not always remain local but can propagate to the brain via multiple immune-to-brain communication pathways that recruit microglial cells in the brain parenchyma and ultimately alter the metabolism and activity of neurotransmitters (2). Infectious episodes during which affected individuals feel sick and behave in a sick way, with signs of anorexia and fatigue, are a typical example of the behavioral impact of the inflammatory process. The fact that inflammation-induced sickness behavior can be alleviated by peripheral as well as intracerebral administration of antagonists of inflammatory cytokines or their receptors attests to the importance of periphery-to-brain communication in the pathophysiology of fatigue (3).

Considering inflammation and its spread to the brain as a possible cause of fatigue is insufficient because it overlooks how inflammation disrupts energy metabolism and leads to exhaustion. One way to address this is to view inflammation as a process that imposes metabolic constraints on the body because of the energy required to mount a fever and support rapid immune cell proliferation and activation in response to pathogen-associated molecular patterns. The inflammatory response consumes energy by shifting immune cell metabolism from oxidative phosphorylation to aerobic glycolysis (4, 5). How these metabolic processes influence brain function remained unclear until the discovery of mitotokines such as Growth Differentiation Factor 15 (GDF-15), a circulating molecule induced by cellular stress that can transmit this information to the brain (6, 7). At the cellular level, GDF15 is released in response to various stressors, including inflammation (8-10), mitochondrial dysfunction (11-13), and endoplasmic reticulum stress (14-16). Circulating GDF15 affects the brain by binding to its specific receptor, GDNF Family Receptor Alpha-Like (GFRAL), expressed in neurons in the area postrema and nucleus tractus solitarius complex (17-19). When GDF15 binds to GFRAL, it activates neuronal networks that suppress appetite and promote body weight loss through increased metabolic expenditure. Because of these effects, the focus on GDF15 has primarily been on its role in cancer cachexia (20) and, more recently, in aging-related frailty (21). The fact that fatigue is a common early symptom in both conditions (22, 23) suggests it might also be mediated by GDF15 actions in the brain. To explore this, we used a mouse model of cancer-related fatigue, in which mice trained to run on a wheel to measure their willingness to engage in physical activity were treated with cisplatin, a chemotherapy drug known to cause mitochondrial dysfunction not only in cancer cells but also in healthy tissues (24). Fatigue is the most common symptom among cancer patients undergoing chemotherapy (25, 26). As expected, cisplatin-treated mice could not sustain voluntary wheel running, and this effect was associated with increased circulating GDF15 levels (13). This connection was not coincidental, as GDF15 produced the same effect, and blocking its receptor, GFRAL, alleviated the behavioral effects of cisplatin (13).

Based on these data, the objective of the present study was twofold: first, to assess if the fatigue-inducing effects of GDF15 extend beyond the mitochondrial dysfunction that initially triggered it; second, to determine whether GDF15 also mediates fatigue caused by cellular stress other than mitochondrial dysfunction. For the first part, we used repeated cisplatin administrations, which cause a long-lasting increase in circulating GDF15 levels (13), to determine whether GFRAL immunoneutralization after cisplatin treatment rather than before can still alleviate behavioral fatigue. For the second part, we used the previously reported ability of both endoplasmic reticulum stress and inflammation to stimulate GDF15 production and release. We tested whether immunoneutralization of GFRAL alleviates behavioral fatigue in mice treated with either tunicamycin, a potent antibiotic that induces endoplasmic reticulum stress by inhibiting N-linked glycosylation, leading to an accumulation of unfolded proteins (27), or lipopolysaccharide (LPS), a toll-like receptor 4 agonist that strongly promotes proinflammatory cytokine production (28).

## 2. METHODS

### 2.1 Animal care and ethical statement

All procedures were approved by the Institutional Animal Care and Use Committee (IACUC) of the University of Texas MD Anderson Cancer Center (UT MDACC; Houston, TX, USA) under protocol #00002034-RN00 and #00002034-RN01 and were performed according to the guidelines provided in the NIH Guide for the Care and Use of Laboratory Animals.

### 2.2 Animals

Male and female C57BL/6J mice aged 10-14 weeks were purchased from The Jackson Laboratory (Bar Harbor, ME, USA) and housed in the animal vivarium at MDACC, which is maintained at approximately 23°C. After a 1- to 4-week quarantine/acclimation period upon arrival in the vivarium, mice were housed individually. They were provided with food (5053 Irradiated Rodent Diet 20; 24.5% kcal from protein, 13.1% fat, 62.4% carbohydrates; LabDiet, St. Louis, MO, USA) and water *ad libitum*. A 12:12 h light:dark cycle, with lights off at 19:00 CST and on at 07:00 CST, was maintained for the duration of the experiments.

### 2.3 Reagent preparation and administration

Cisplatin (Accord Healthcare Inc.; Durham, NC, USA) was diluted in sterile phosphate buffer solution (PBS) to a concentration of 0.46 mg/mL and administered via intraperitoneal injection at 2.3 mg/kg/day (29, 30). Tunicamycin (Sigma-Aldrich; cat# T7765; Saint Louis, MO) was dissolved in 95% ethanol at 1 mg/mL, then diluted in sterile PBS to 0.05 mg/mL before being administered at 0.25 mg/kg via intraperitoneal injection (31). Lipopolysaccharide (LPS; serotype O127:B8; Sigma-Aldrich, St-Louis, MO) was diluted in sterile PBS at 0.1 mg/mL and administered via intraperitoneal injection at 0.5 mg/kg (32). The anti-murine GFRAL neutralizing antibody (GFRALna, Eli Lilly Inc.) and its corresponding isotype control were each diluted in sterile PBS to 2 mg/mL and administered via subcutaneous injection at 10 mg/kg (13). Experimental timelines for each experiment depended on the experimental goal and design (see Experimental Design section).

### 2.4 Experimental design

#### 2.4.1. Experiment #1: GFRAL immunoneutralization as both a preventative and curative measure for cisplatin-induced wheel running fatigue

Previous studies from our lab and others have shown that GDF15 and GFRAL contribute to the negative side effects of cisplatin treatment and that targeted neutralization of this mitokine or its receptor can reduce these effects (Lee et al. 2023; Chelette et al. 2023; Breen et al. 2020). Specifically, our prior work demonstrated that GFRALna prevented weight loss and reduced behavioral fatigue in mice treated with one cycle of five consecutive days of cisplatin. To build on these findings and assess whether GFRALna could not only prevent but also aid recovery from multiple cycles of cisplatin, male and female mice were provided with running wheels as previously described. After a 12-day training period, mice were divided into 8 treatment groups based on a 2 (Male vs Female) x 2 (GFRALna vs Isotype control) factorial design, with 6 mice per group. We investigated the preventive and curative effects of GFRALna separately. Due to limited supplies of the proprietary GFRALna and previous results showing no effect of GFRALna or isotype control in PBS-treated mice, we omitted this control group. All mice received intraperitoneal cisplatin at 2.3 mg/kg/day for two 5-day cycles separated by a 5-day rest. Mice in the Preventive groups received subcutaneous injections of GFRALna (or isotype control) at 10 mg/kg/dose for three doses per cycle of cisplatin, starting the day before the first cisplatin dose with 48 hours between doses. Mice in the Curative groups received the same injections at 10 mg/kg/dose for three doses, beginning the day after the last dose of the second cisplatin cycle, with 48 hours between doses. Baseline wheel running for each mouse was calculated as the average number of wheel revolutions during the three 12-hour dark phases before the first injection, and daily wheel running is reported as a percentage of this baseline.

#### 2.4.2. Experiment #2: GDF15 response to tunicamycin and LPS in mice

To confirm that tunicamycin administration increases circulating GDF15, mice received a single dose of tunicamycin at 0.25 mg/kg. After 24 hours, the mice were exposed to CO_2,_ and blood was collected via cardiac puncture with 22-gauge needles and 1-mL syringes coated with EDTA. The blood samples were kept on ice until centrifugation at 7,000 x *g* for 10 minutes at 4°C. The plasma supernatant was then collected and stored at -80°C until analysis. To test whether LPS administration increased circulating GDF15, mice were injected with a single dose of LPS at 0.5 mg/kg. After 2 hours, which corresponds to the peak GDF15 response (28), plasma samples were collected as previously described. Plasma GDF15 levels were measured using a sandwich ELISA (Mouse DuoSet GDF15 ELISA, cat# DY6385; R&D Systems, Inc., Minneapolis, MN, USA). The ELISA was performed following the manufacturer’s instructions, with one modification: because initial data indicated plasma concentrations outside the standard curve range, the highest standard concentration was adjusted to 1000 pg/mL rather than 500 pg/mL.

#### 2.4.3. Experiment #3: Wheel running response to tunicamycin and LPS in mice with and without GFRAL immunoneutralization

To determine whether GDF15-GFRAL signaling mediates behavioral fatigue caused by tunicamycin or LPS administration, a separate, mixed-sex cohort was treated as follows. Mice were single-housed and given free access to a running wheel in their home cage (Low Profile Wireless Running Wheel; ENV-047; Med Associates Inc., St Albans, VT). After an 18-day training period to allow acclimation to the wheel running devices and establish an individual baseline for each mouse, the mice were assigned to treatment groups in a 3 (Vehicle, Tunicamycin, or LPS) x 2 (GFRALna or Isotype control) factorial design, with groups balanced for wheel running activity. Once assigned, GFRALna or the isotype control was administered at 10 mg/kg via subcutaneous injection. The following day, tunicamycin (0.25 mg/kg), LPS (0.5 mg/kg), or Vehicle (volume-matched) was given via intraperitoneal injection, and on the subsequent day, a second dose of GFRALna or the isotype control was administered at 10 mg/kg subcutaneously. We monitored and recorded wheel running and body weight during acclimation, throughout the injection period, and during recovery. Each mouse’s baseline was calculated as the mean number of wheel revolutions during the three 12-hour dark-phase periods preceding the first GFRALna injection. Wheel running on each day is reported as a percentage of this baseline.

### 2.5 Statistical analysis

For Experiments #1 and #3, the percent of baseline body weight and percent baseline wheel running were analyzed separately for each sex using two-way (treatment x time) ANOVA with Time as a repeated measure (within-subject factor) and Treatment as a between-subjects factor. Post hoc analyses of group differences were conducted at each time point using the Holm-Šídák method to correct for multiple comparisons. For Experiment #2, plasma concentrations of GDF15 were analyzed using a one-way ANOVA comparing PBS, Tunicamycin, and LPS, with post hoc multiple comparisons corrected using the Holm-Šídák method. he threshold for statistical significance for all analyses was set at α=0.05. Data in graphs are shown as group means ± standard error of the mean (SEM). Data were organized and archived in Microsoft Excel. Statistical analyses and graph creation were performed using GraphPad Prism (Version 10.4.0, GraphPad Software, San Diego, CA, USA). Figure panels were designed and assembled using the open-source software Inkscape (Inkscape Project, inkscape.org). Experimental timelines were generated with BioRender.com.

## 3. RESULTS

### 3.1. GFRAL immunoneutralization both prevents and restores wheel running deficits and body weight loss in a multicycle dosing model of cisplatin in male and female mice

For Experiment #1, because the injection schedules for GFRALna differed between the Curative and Preventive treatment groups, we analyzed the data collected in these groups as separate cohorts. Also, for ease of presentation and to emphasize the role of GFRALna, and because of differing responses to cisplatin, we analyzed males and females as separate cohorts. The time course of the preventive and curative GFRALna experiments is shown in Fig. 1A and Fig. 2A, respectively.

**Fig. 1.**
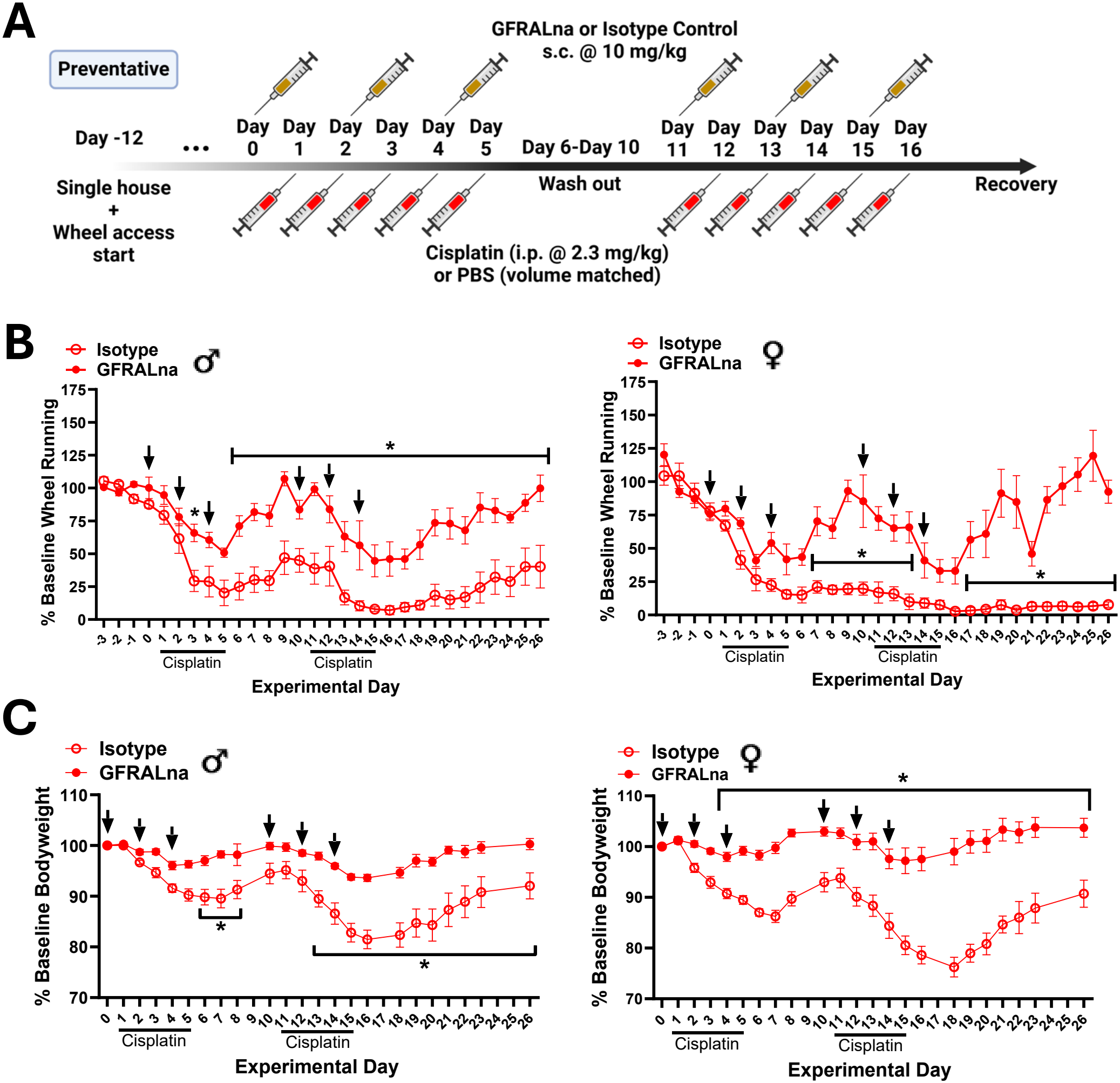
GFRALna prevents cisplatin-induced bodyweight loss and wheel-running fatigue. A) Experimental timeline and design. B) Line graphs of percent baseline wheel-running changes over the experimental time course. C) Line graph showing percent baseline bodyweight changes over the experimental time course. Symbols indicate group means, and error bars indicate the standard error of the mean. * indicates Experimental Days on which the GFRALna group was statistically significantly different from the Isotype group according to post hoc multiple comparison testing corrected with the Holm-Sidak method. N=6 for all treatment groups. Downward black arrows indicate GFRALna/Isotype doses, and the black line under the horizontal axis represents the 5-day cisplatin cycles.

**Fig. 2.**
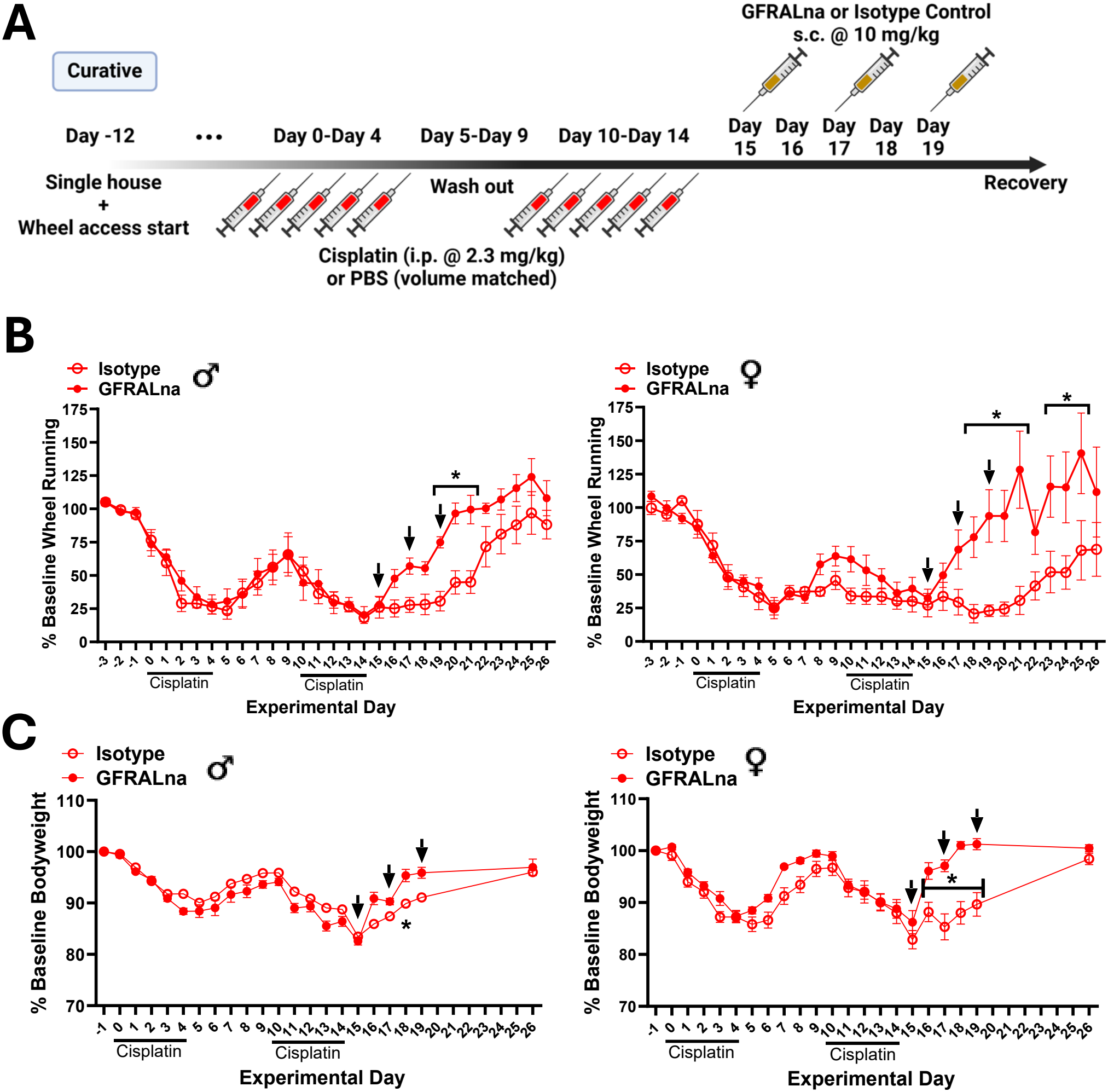
GFRALna treats cisplatin-induced bodyweight loss and wheel-running fatigue when administered curatively after completion of cisplatin treatment. A) Experimental timeline and design. B) Line graphs of percent baseline wheel-running changes over the experimental time course. C) Line graph showing percent baseline bodyweight changes over the experimental time course. Symbols indicate group means, and error bars indicate the standard error of the mean. * indicates Experimental Days on which the GFRALna group was statistically significantly different from the Isotype group according to post hoc multiple comparison testing corrected with the Holm-Sidak method. N=6 for all treatment groups. Downward black arrows indicate GFRALna/Isotype doses, and the black line under the horizontal axis indicates the 5-day cisplatin treatment.

Both male and female mice that received the Preventive GFRALna injection schedule were protected from cisplatin-induced weight loss (Fig. 1C). In the male cohort, maximal weight loss occurred on Day 16 for both the GFRALna-treated mice (93.6%) and the Isotype-treated mice (81.5%), and mice from the GFRALna group weighed statistically significantly more than mice from the Isotype group on Day 6 – Day 8, and Day 13 – Day 26 (Fig 1C, bottom left). In the female cohort, maximal weight loss occurred on Day 15 for the GFRALna-treated mice (97.2%) and on Day 18 for the Isotype-treated mice (76.2%), with the two groups statistically significantly different from Day 4 to Day 26 (Fig 1C, bottom right). Statistical analysis revealed significant main effects of Time and Treatment as well as Time x Treatment interactions in both the Male (Time: F(22,220)=22.9; *p*<0.001 | Treatment: F(1,10)=17.8; *p*=0.002 | Time x Treatment: F(22,220)=6.9; *p*<0.001) and Female cohorts (Time: F(22,220)=22.2; *p*<0.001 | Treatment: F(1,10)=42.5; *p*<0.001 | Time x Treatment: F(22,220)=15.7; *p*<0.001). A similar protective effect of Preventive GFRALna was observed in wheel-running behavior in both male and female cohorts. Male GFRALna mice ran significantly more than Isotype controls on Day 3 and Day 6– Day 26, whereas female GFRALna mice ran more than Isotype controls on Day 7–Day 13 and Day 17–Day 26 (Fig 1B). Statistical analysis revealed significant main effects of Time and Treatment, and a statistically significant Time x Treatment interaction in the male cohort (Time: F(29,290)=24.5; *p*<0.001 | Treatment: F(1,10)=18.0; *p*=0.002 | Time x Treatment: F(29,290)=4.3; *p*<0.001) and in the female cohort (Time: F(29,290)=19.1; *p*<0.001 | Treatment: F(1,10)=40.9; *p*<0.001 | Time x Treatment: F(29,290)=9.5; *p*<0.001).

The Curative treatment schedule of GFRALna facilitated faster body weight recovery after multiple cycles of cisplatin in both males and females (Fig. 2C). Maximal weight loss occurred on Day 15 in the male cohort and was similar in GFRALna (82.6%) and Isotype (83.4%) treated mice, but the GFRALna group weighed significantly more than the Isotype group in the recovery period, reaching statistical significance on Day 18. Statistical analysis revealed a significant main effect of Time, but not Treatment, and a significant Time x Treatment interaction (Time: F(21,210)=37.2; *p*<0.001 | Treatment: F(1,10)=0.2; *p*=0.67 | Time x Treatment: F(21,210)=4.0; *p*<0.001). In the female cohort, maximal weight loss also occurred on Day 15 and did not differ before GFRALna (86.2%) and Isotype (82.8%) treatment. The GFRALna-treated females consistently weighed more than the Isotype-treated females during the recovery period, reaching statistical significance on Day 16 – Day 19, with a repeated measures 2-way ANOVA revealing the main effects of Time and Treatment and the Time x Treatment interaction to all be statistically significant (Time: F(21,210)=41.6; *p*<0.001 | Treatment: F(1,10)=6.8; *p*=0.03 | Time x Treatment: F(21,210)=8.3; *p*<0.001)(Fig 2C, top right). In wheel running, curative GFRALna injections facilitated a faster, more complete recovery from cisplatin in both males and females (Fig. 2B). In the male cohort, GFRALna-treated mice recovered to baseline (96.5%) by Day 20, whereas Isotype-treated mice never recovered to baseline, reaching only 88.1% by the final experimental day. Similarly, in the female cohort, the GFRALna-treated mice recovered back to baseline (128.2%) on Day 21, whereas the Isotype-treated mice failed to fully recover (68.7%) by the final experimental day. GFRALna-treated mice ran significantly more than Isotype controls on Day 19 – Day 21 in the male cohort and Day 18 – Day 21 and Day 23 – Day 25 in the female cohort. Statistical analysis revealed a significant main effect of Time, but not of Treatment. The Time x Treatment interaction was significant in the male cohort (Time: F(29,290)=35.0; *p*<0.001 | Treatment: F(1,10)=2.5; *p*=0.15 | Time x Treatment: F(29,290)=3.1; *p*<0.001). In the female cohort, statistical analysis revealed significant main effects of Time and Treatment and a significant Time x Treatment interaction (Time: F(29,290)=10.9; *p*<0.001 | Treatment: F(1,10)=6.4; *p*=0.03 | Time x Treatment: F(29,290)=4.0; *p*<0.001).

### 3.2. Tunicamycin and LPS increase circulating levels of GDF15 in male mice

The time course of this experiment is shown in Fig. 3A. Both tunicamycin- and LPS-treated mice had significantly higher plasma GDF15 concentrations than vehicle-treated mice, as evidenced by post hoc multiple comparisons testing corrected using the Holm-Šídák method (1-way ANOVA: F(2,8)=22.9; *p*<0.001) (Fig. 3B).

**Fig. 3.**
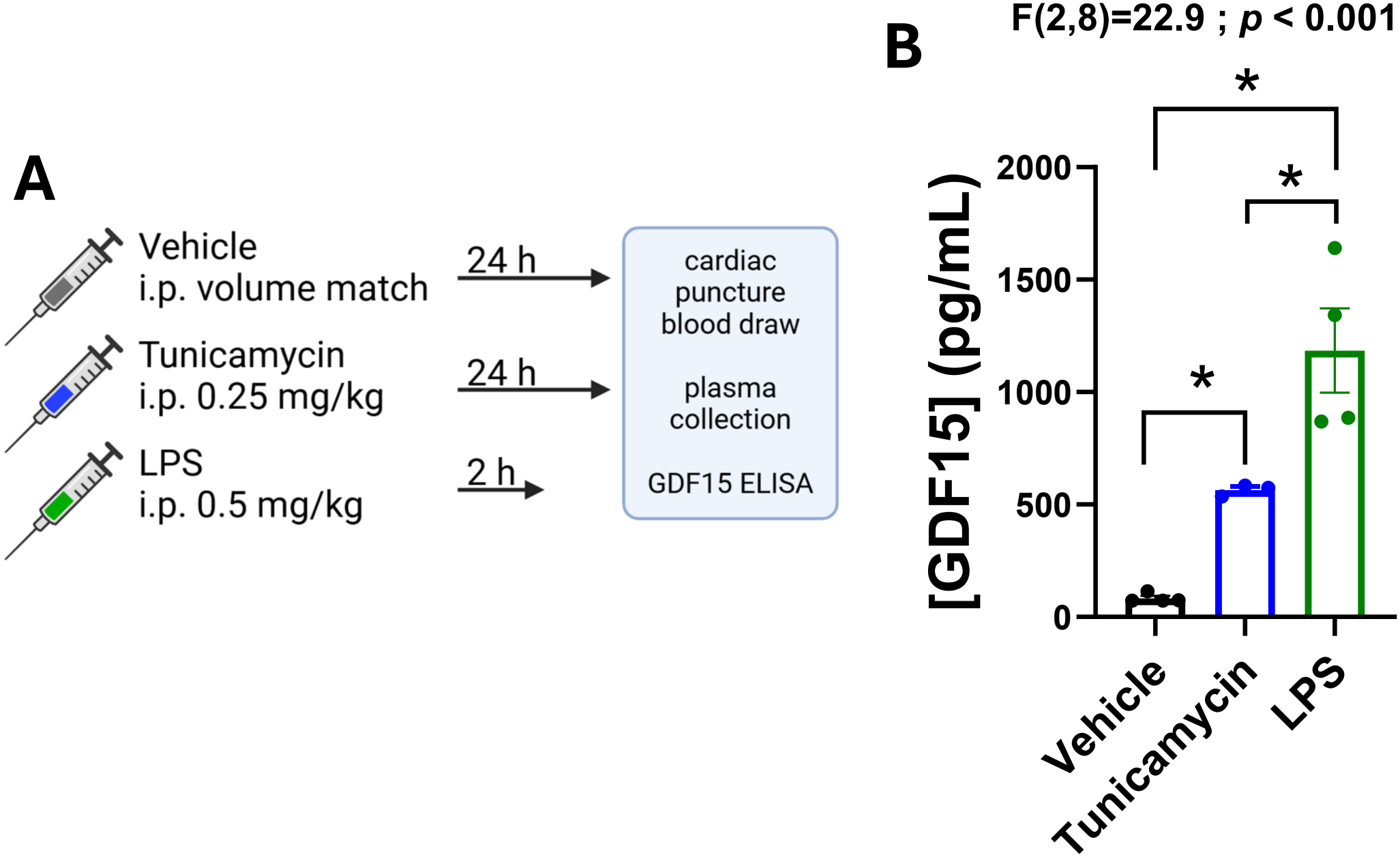
GDF15 plasma levels in tunicamycin- and LPS-treated mice - A) Experimental timeline and design. B) Bar graph showing the ELISA results for quantifying GDF15 in the plasma of tunicamycin (n=3; 24h delay), LPS (n=4; 2h delay), and Vehicle (n=4; 24h delay) treated mice. Bars indicate group means. Error bars indicate the standard error of the mean. * indicates statistically significant group mean differences according to Holm-Šídák’s multiple comparison test after 1-way ANOVA.

### 3.3. GFRAL immunoneutralization alleviates behavioral fatigue induced by tunicamycin but not by LPS

The time course of this experiment is shown in Fig. 4A. Mice administered either tunicamycin or LPS lost body weight compared with vehicle-treated mice receiving the isotype control, with differences reaching statistical significance on Day 2–Day 4 for LPS+Isotype-treated mice and Day 2–Day 5 for Tunicamycin+Isotype-treated mice (Fig. 4C). Statistical analysis revealed significant main effects of Time and Treatment as well as a statistically significant Time x Treatment interaction (Time: F(6,396)=63.5; *p*<0.001 | Treatment: F(5,66)=11.2; *p*<0.001 | Time x Treatment: F(30,396)=16.3; *p*<0.001). Tunicamycin-treated mice that received GFRALna were protected from weight loss, whereas LPS-treated mice that received GFRALna were no different from LPS-treated mice that received the isotype control. Maximal weight loss in the LPS+Isotype (-10.9%) and LPS+GFRALna (-8.9%) groups occurred on Day 2 (the day after administration of LPS), and at no point was there a statistically significant difference between these groups. Maximal weight loss in the Tunicamycin+GFRALna (-3%) and Tunicamycin+Isotype (-11.3%) groups occurred on Day 4, and these two groups differed significantly on Day 2, Day 3, Day 4, and Day 5.

**Fig. 4.**
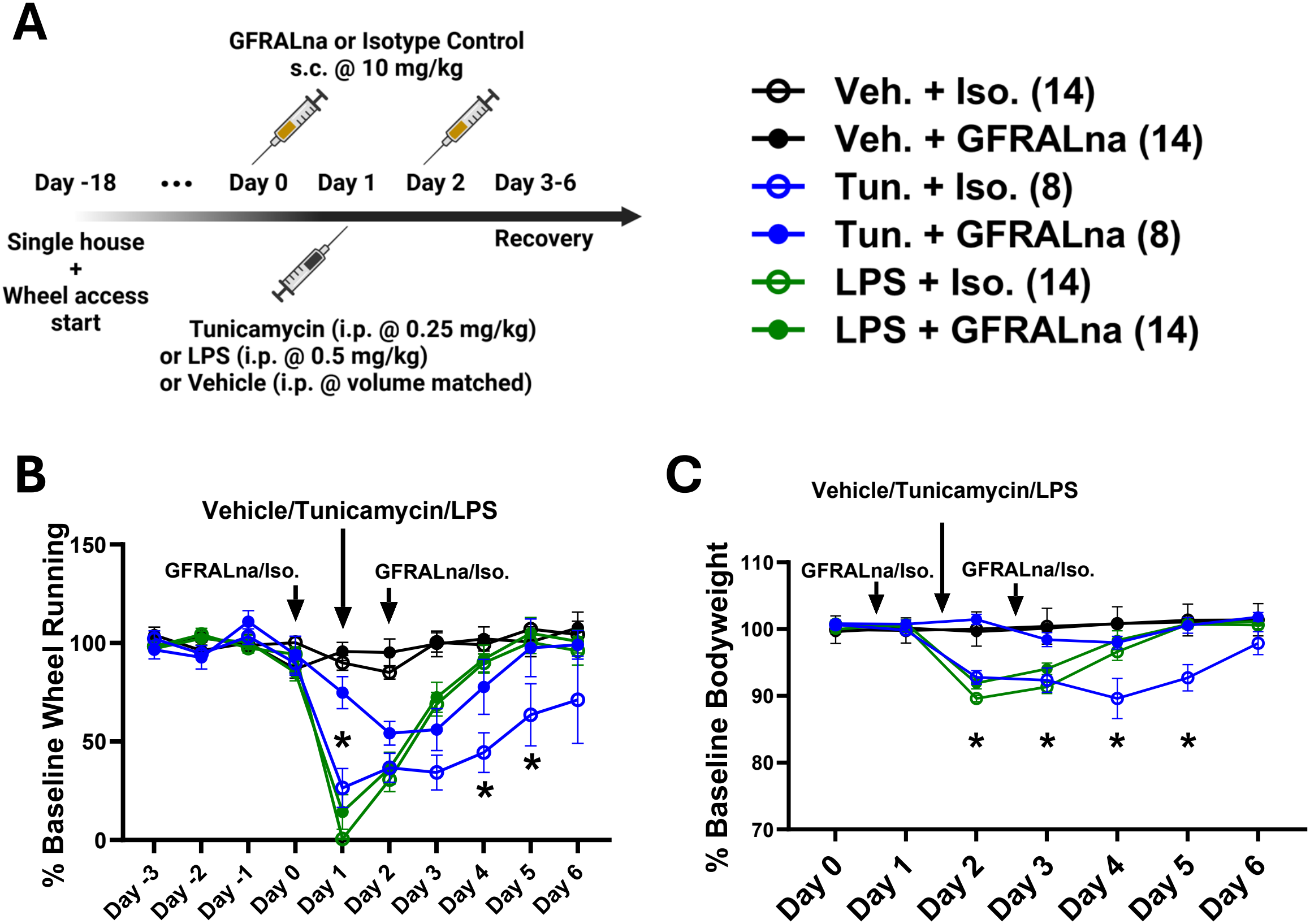
GFRALna prevents tunicamycin- but not LPS-induced bodyweight loss and wheel running decrease in mice - A) Experimental timeline and design. B) Line graphs of the percent baseline wheel running during the experimental time. C) Line graphs showing percent baseline body weight changes over the experimental time course. Symbols indicate group means, and error bars indicate the standard error of the mean. * indicates timepoints at which Tunicamycin+GFRALna group differs significantly from Tunicamycin+Isotype group. Numbers of mice in each treatment group in parentheses.

Similarly, mice that received tunicamycin or LPS in combination with the isotype control showed reduced baseline wheel running compared with vehicle-treated mice, reaching statistical significance for LPS+Isotype-treated mice on Day 1–Day 3 and for tunicamycin+Isotype-treated mice on Day 1–Day 6 (Fig. 4B). Again, treatment with GFRALna limited the reduction in tunicamycin-treated mice but had no effect in LPS-treated mice. Statistical analysis revealed significant main effects of Time and Treatment as well as a significant Time x Treatment interaction (Time: F(9,594)=68.2; *p*<0.001 | Treatment: F(5,66)=10.7; *p*<0.001 | Time x Treatment: F(45,594)=9.9; *p*<0.001). The LPS+Isotype group and LPS+GFRALna group did not differ significantly throughout the experimental time course, with both groups recovering to baseline by Day 6 (96.1% and 100.8%, respectively). Wheel running was significantly lower in the Tunicamycin+Isotype group than in the Tunicamycin+GFRALna group on Day 1, Day 4, and Day 5, and did not recover to baseline by Day 6 (71.2% Isotype vs 99.1% GFRALna).

## 4. DISCUSSION

The current findings confirm that immunoneutralization of GFRAL, the GDF15 receptor, alleviates cisplatin-induced body weight loss and reduced wheel running, both caused by cisplatin, an inducer of mitochondrial dysfunction, and demonstrate that the same effects are observed when the neutralizing antibody to GFRAL is administered curatively after completion of cisplatin treatment, rather than only preventively before and during cisplatin treatment. Our results also show that increased circulating GDF15 levels are not always responsible for the decreased voluntary wheel-running activity and body weight loss induced by other cellular stressors. Both tunicamycin, an inducer of endoplasmic reticulum stress, and LPS, an inducer of systemic inflammation, increased circulating GDF15 levels, caused body weight loss, and reduced voluntary wheel running in mice. However, immunoneutralization of GFRAL reduced body weight loss and wheel-running decline in tunicamycin-treated mice but had no effect in LPS-treated mice.

To explain why GFRAL immunoneutralization not only prevents but also reverses the deleterious effects of cisplatin on voluntary wheel running, it is important to note that, as previously reported, cisplatin has long-lasting effects on circulating GDF15 levels (13). More specifically, cisplatin administered at 2.83 mg/kg for 5 consecutive days increased plasma GDF15 levels for at least 12 days after treatment ended. The present data show that the protracted GDF15 response to cisplatin remains fully biologically active, with no evidence of receptor resistance.

Given that the GDF15 response to LPS is higher than that to cisplatin and tunicamycin, it is tempting to attribute the failure of GFRAL immunoneutralization to block LPS-induced fatigue to an insufficient dose of the neutralizing antibody. However, this is unlikely, as our results align with other negative findings from previous studies that attempted to antagonize GDF15 or GFRAL to alleviate LPS-induced anorexia and activation of the hypothalamic-pituitary-adrenal axis. Both outcomes were unaffected by genetic deletion of GDF15 or GFRAL (9, 10, 28). Notably, increases in circulating corticosterone levels in response to tunicamycin and cisplatin were no longer observed in GDF15 knockout mice (9).

To understand these differences, it is necessary to consider what is common and what varies in the cellular response to stressors. Inflammation, endoplasmic reticulum stress, and mitochondrial dysfunction are all associated with the integrated stress response, an evolutionarily conserved intracellular signaling network that helps cells, tissues, and organisms adapt to changing environments and maintain health (33). GDF15 can be considered an effector of the integrated stress response that serves to improve systemic metabolic homeostasis (34). However, the way this is achieved depends on the nature of the cellular alterations underlying the integrated stress response and the metabolic state of the affected cells. In cisplatin-induced mitochondrial damage, the electron transport chain and oxidative phosphorylation are compromised (35), and cells protect themselves from further damage by shifting metabolism from glucose to beta-oxidation of fatty acids (36). By reducing nutrient intake and facilitating the mobilization of free fatty acids via beta-adrenergic signaling (8, 37), the brain-mediated effects of GDF15 contribute to the metabolic adjustments necessary for this form of mitochondrial damage. However, they also create the metabolic condition for fatigue to emerge. Although this situation is beneficial in the short term by conserving energy until mitochondrial damage is repaired, it can become detrimental when it becomes chronic. In the context of endoplasmic reticulum stress and its associated unfolded protein response, proteins other than those directly involved in the stress response, including GDF15, can no longer fold into biologically active 3-D shapes, implying that cellular metabolism must rest until the bottleneck represented by the endoplasmic reticulum can function normally. This outcome is analogous to that resulting from mitochondrial dysfunction, which is not surprising, as the endoplasmic reticulum and mitochondria are intimately physically and functionally interconnected (38, 39). In inflammation, the context is different: the integrated stress response promotes the inflammatory response but also helps control it by acting as an anti-inflammatory mechanism that limits its extent (40). This is in accordance with the initial characterization of GDF15 as a Macrophage Inhibitory Cytokine (MIC-1) (41).

The present study has some limitations. First, we did not investigate the cellular origin of GDF15 under the various conditions that induced it. Because the interventions used to trigger the integrated stress response were systemic, GDF15 was likely produced by multiple cell types and tissues. Identifying these would have required tissue-specific GDF15 knockout mice. However, our main goal was to understand whether GFRAL, expressed in neurons of the hindbrain, transmits the peripheral GDF15 signal to the brain. Second, we relied solely on pharmacological methods and did not employ transgenic approaches using mice lacking GDF15 or GFRAL. Since our focus was on GFRAL, which is mainly found in neurons of the area postrema—a circumventricular region outside the blood-brain barrier—using a neutralizing antibody against this receptor was appropriate. Third, we did not perform a detailed dose-response study but based our choices on previously published data, including our own, to determine the proper dose and timing of administration of the molecular agents we used.

Despite these limitations, we can conclude that the dissociation observed in the present study between inflammation, on one hand, and mitochondrial dysfunction/endoplasmic reticulum stress, on the other, regarding the role of GDF15 in the development and persistence of fatigue, imposes limits on the validity of the concept that GDF15 acts as “a hormone conveying somatic distress to the brain” (7). Our data on the role of GDF15 in behavioral fatigue induced by various cellular stressors clearly show that elevated circulating GDF15 cannot be interpreted as causal until this possibility has been thoroughly tested.

## Acknowledgments

We would like to thank Dr. Paul Emmerson and Dr. Ricardo Samms (Eli Lilly, Indianapolis, IN) for providing GFRALna and for their scientific insights into the results of the present experiments.

Supported by the National Institutes of Health (R01 CA193522, R01 NS073939, R21 NS130712) and an MD Anderson Cancer Center Support Grant (P30 CA016672).

## CRediT authorship contribution statement

**Brandon Chelette:** Investigation, Visualization, Data curation, Formal analysis, Writing & editing. **Chinenye Chidomere and Lisa Abe**: Investigation, Visualization, and Data curating. **Robert Dantzer:** Conceptualization, Formal analysis, Funding acquisition, Methodology, Project administration, Resources, Supervision, Validation, Visualization, Writing – original draft, review & editing.

